# Conductive particles do not favour electric syntrophy in sediment slurries from a restored coastal lagoon

**DOI:** 10.64898/2026.12.18.775128

**Authors:** Karina Hernández-Garcia, Satoshi Kawaichi, Cintia Organo Quintana, Amelia-Elena Rotaru

## Abstract

Coastal wetland restoration is expanding, yet methanogenic pathways in newly flooded sediments are poorly known. Conductive interspecies electron transfer (CIET), an alternative to H_2_/formate syntrophy, has been demonstrated in iron-rich sediment incubations where conductive minerals and electroactive microorganisms were abundant. Whether this mineral and microbial legacy is required remains unknown. Here we test this in Gyldensteen Coastal Lagoon, Denmark, former farmland re-flooded with seawater in 2014, lacking terrigenous conductive particle sources. We expected a young and plastic methanogenic community to adopt CIET readily when provided with conductive particles. Amplicon sequencing showed that H₂/formate syntrophs of *Syntrophobotulaceae*/*Gracilibacter* (∼6% of bacteria) were well represented with depth in the methanogenic zone alongside H_2_-utilizing *Methanobacterium* and type II acetoclastic *Methanosarcina*, while CIET-associated *Geobacterales* were rare (<0.2% of bacteria). Neither magnetite nor granular activated carbon changed the methane production rate or enriched electrogenic bacteria capable of CIET. Instead, in all incubations with or without conductive particles, *Syntrophotalea* became the dominant putative syntrophic partner of *Methanobacterium*, alongside enriched *Methanosarcina*. Conductive particles thus did not redirect electron flow towards CIET, and their input alone cannot be assumed to induce CIET in restored wetlands, suggesting that CIET depends on a pre-existing microbial or mineral legacy.

## Introduction

In marine sediments, organic matter degradation proceeds along a redox cascade in which sulfate-reducing bacteria dominate organic matter mineralization above the sulfate-methane transition zone (SMTZ), while methanogenic archaea take over below it (Canfield et al., 2005; Jørgensen, 2021). Methanogens use only a narrow range of substrates (Conrad, 2007; Liu & Whitman, 2008; Thauer et al., 2008; Sowers, 2009), and primarily depend on syntrophic bacterial partners that ferment more complex organic intermediates and transfer reducing equivalents to methanogens. There are two modes by which reducing equivalents can be transferred between syntrophs and methanogens. The classical mode relies on the diffusion of H_2_ or formate from the fermenting bacterial partner to the methanogen, H_2_/formate-dependent interspecies electron transfer (HIT/FIT) (McInerney et al., 2008, 2009). The alternative, more recently described mode comprises direct interspecies electron transfer (DIET) and conductive particle-mediated interspecies electron transfer (CIET) (Kouzuma et al., 2015; Lovley, 2017; Rotaru et al., 2021; Lovley & Holmes, 2022), which bypass diffusible carriers altogether, with electrons flowing directly through cell-to-cell contacts or conductive particles in the cell’s surroundings (Kato et al., 2012b; Rotaru et al., 2021; Lovley & Holmes, 2022). CIET is best documented in *Geobacter*–*Methanosarcina* consortia and can be facilitated by external electron-conducting materials such as magnetite or granular activated carbon (GAC) (Chen et al., 2014; Liu et al., 2012; Rotaru et al., 2014b). However, CIET-syntrophy has been primarily reported in synthetic laboratory consortia, and suggested to occur in various natural and engineered environments (Rotaru et al., 2021).

Recently, novel CIET-syntrophic consortia have been identified in a handful of iron-rich coastal and lacustrine systems (Rotaru et al., 2018, 2019; Jovicic et al., 2026). In these environments, natural and climate-driven erosion delivers rock and terrigenous material from the mountainous shorelines to sediments, including iron oxides like magnetite, and wildfire-derived chars, that can serve as (semi)conductive conduits for CIET (Maher & Taylor 1988; Middelburg et al., 1999; Schmidt & Noack, 2000). Laboratory enrichments established from such sediments with conductive particle amendments led to the enrichment of CIET-syntrophic consortia that proved obligately dependent on the extracellular conductive matrix and could not survive in its absence (Rotaru et al., 2018, 2019; Jovicic et al., 2026). Whether CIET-syntrophy reflects a general property of iron-rich coastal systems, or whether it depends on natural conductive particle legacy that selects for and maintains CIET-capable guilds, remains unclear.

To address this a reference system is needed where such a legacy is absent, one where conductive particles have not historically shaped the syntrophic community, so that experimentally adding them reveals whether the community response is driven by the conductive particles themselves or by the pre-existing ecological architecture of the receiving community. Gyldensteen coastal lagoon, on the north coast of Fyn, Denmark, offers exactly this. The surrounding landscape is flat agricultural land with no mountains, forests, or other terrigenous sources that would deliver conductive particles such as magnetite or wildfire-derived char to the sediment. The area was originally drained in 1871 to reclaim 616 hectares of coastal shallow areas and salt meadows for agriculture, but after ∼140 years of agricultural use, the Aage V. Jensen Nature Foundation acquired the area and restored it to a wetland ecosystem by deliberate seawater flooding in 2014 (Petersen et al., 2023; Kristensen et al., 2024). The resulting lagoon spans 214 hectares, with an average depth of approximately one meter. While the average tidal amplitude is about 0.4 meters, strong winds can cause significant water level fluctuations of up to one meter. Throughout the year, salinity levels remain stable between 20 and 25, while water temperatures vary from a winter low of near 0°C to a summer high of ∼20°C. Aside from a few small agricultural drainage channels in the south, there are few sporadic freshwater inputs from the lake nearby (Petersen et al., 2023). Furthermore, because its sediment community was reshaped by seawater flooding in 2014, Gyldensteen allows us to test whether a community recently altered by flooding can respond more rapidly to a new perturbation such as conductive amendment. Prior work at the site showed that CO₂ and CH₄ fluxes depend on soil biogeochemistry and temperature, that these patterns shifted after flooding, and that saltwater inundation suppressed both gas emissions (Petersen et al., 2023). Seawater flooding caused rapid and substantial shifts in microbiome composition, with labile organic matter availability becoming the primary driver of subsequent community succession (Sjøgaard et al., 2018). Below 2 cm, the bacterial community shifted upon flooding and changed little over the following six months (Sjøgaard et al., 2018). However, the methanogenic community that established following these early successional dynamics has not previously been characterised.

We hypothesised that the recent reorganisation of the microbial community following agricultural abandonment and seawater flooding would make the Gyldesteen community more responsive to conductive particles than communities of mature coastal ecosystems, and that experimental addition of conductive particles to this conductive-mineral-poor matrix could redirect syntrophic electron flow toward CIET-networks. To test this, we (i) resolved the depth-dependent geochemistry of methane, sulfate, dissolved Fe²⁺ and solid-phase iron fractions; (ii) characterised the bacterial and archaeal community structure across the SMTZ and methanic zone using 16S rRNA gene sequencing; and (iii) probed the functional response of the methanogenic community in slurry microcosms amended with conductive (magnetite, GAC) or non-conductive (ceramic beads) particles, and with different methanogenic substrates.

## Results and Discussion

Gyldensteen lagoon sediments showed a pattern inconsistent with our hypothesis. Despite the expected responsiveness of a recently reorganised community lacking a conductive particle legacy, and the presence of substantial solid-phase iron minerals and a shallow SMTZ, *Geobacteraceae* and other CIET-associated taxa remained rare. Instead, bacterial lineages associated with H_2_/formate-dependent syntrophy increased sharply below the sulfate-reduction zone. Conductive particle amendments neither enhanced methane production nor redirected the syntrophic community toward CIET-associated taxa. These results demonstrate that the absence of a conductive particle legacy did not render the Gyldensteen community responsive to conductive particles, and that pre-established HIT/FIT-syntrophic networks resisted rewiring by conductive particles despite a history of disturbance.

### Geochemistry

To characterize the geochemical settings, we examined depth profiles of methane, porewater sulfate and dissolved ferrous iron (Fe^2+^) (Fig. 1). Methane concentrations increased with depth, reaching the highest values below 25 cm (Fig. 1b). Sulfate declined from ∼ 14 mmol L^-1^ near the sediment surface to ∼5 mmol L^-1^ below 20 cm (Fig. 1c). The sulfate-methane transition zone (SMTZ) occurred between 20 and 25 cm comparable to shallow SMTZs reported from the Baltic Sea (Jørgensen, 2021), and Gotland Basin sediments (Lapham et al., 2024).

**Fig. 1.**
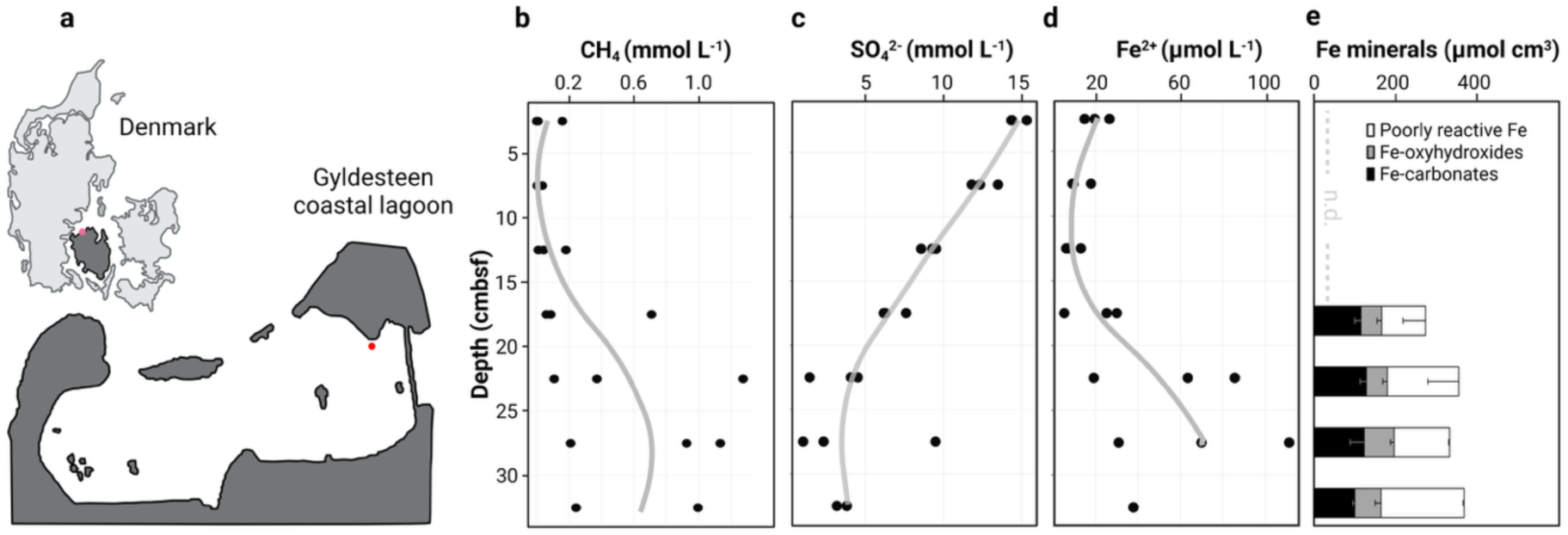
| **Sampling site and in situ biogeochemical profiles of sediment cores from a coastal lagoon. a,** Blue dot indicates the location of the Gyldesteen coastal lagoon, inlet, on the island of Fyn, Denmark; the red dot indicates the sampling site. **b,** Methane concentration with sediment depth. **c,** Porewater sulfate concentration with sediment depth. **d,** Porewater ferrous iron concentration with sediment depth. **e,** Solid phase iron mineral fractions below 15 cm depth, including acetate-extractable Fe-carbonates, dithionite-extractable Fe-oxyhydroxides, and HCl-extractable poorly reactive Fe-minerals. Oxalate-extractable magnetite could not be detected. n.d., not determined (Fe fractions not measured for these samples). Gray lines in b-d show smoothed fits through depth-wise means and are shown only as visual guides. Data are from four sediment cores (n=4).

Dissolved Fe^2+^ increased from ∼5 µM at the surface to ∼111 µM at depth, with a marked increase below 15 cm (Fig. 1d) consistent with active iron reduction, and comparable to Fe^2+^ profiles reported from the Baltic Sea (Slomp et al., 2013; Van Helmond et al., 2020) and coastal North Sea sediments (Oni et al., 2015).

Solid-phase iron quantification below 15 cm revealed distinct mineral distributions (Fig. 1e). Acetate-extractable Fe carbonates remained stable between 15-30 cm, before declining. Dithionite-extractable Fe-oxyhydroxides showed minimal depth variation. The poorly reactive Fe-fraction dominated the solid-phase iron pool, increasing with depth, and reaching maximum values below 30 cm. Critically, oxalate-extractable magnetite was not detected at all. Although total solid-iron concentrations matched those in Bothnian Bay methanic sediments (Rotaru et al., 2018), Gyldensteen sediments lacked detectable magnetite, weakening but not excluding the possibility of CIET-interactions in the methanic zone.

### Sedimentary microbiome

We examined the sediment microbiome to identify microbial groups capable of supporting methane-forming syntrophic interactions, focusing on taxa affiliated with CIET-partnerships or H_2_/formate-dependent syntrophy. Bacteria dominated all depths, particularly the upper 5 cm. Archaeal relative abundance increased with depth, reaching ∼20% below 15 cm (Fig. 2a) coinciding with the geochemical transition toward the methanic zone near and below the SMTZ. Similar Bacteria:Archaea distribution patterns have been reported from Kattegat Sea and Baltic Sea sediments (Buongiorno et al., 2017; Chen et al., 2017; Zinke et al., 2017; Marshall et al., 2018).

**Fig. 2.**
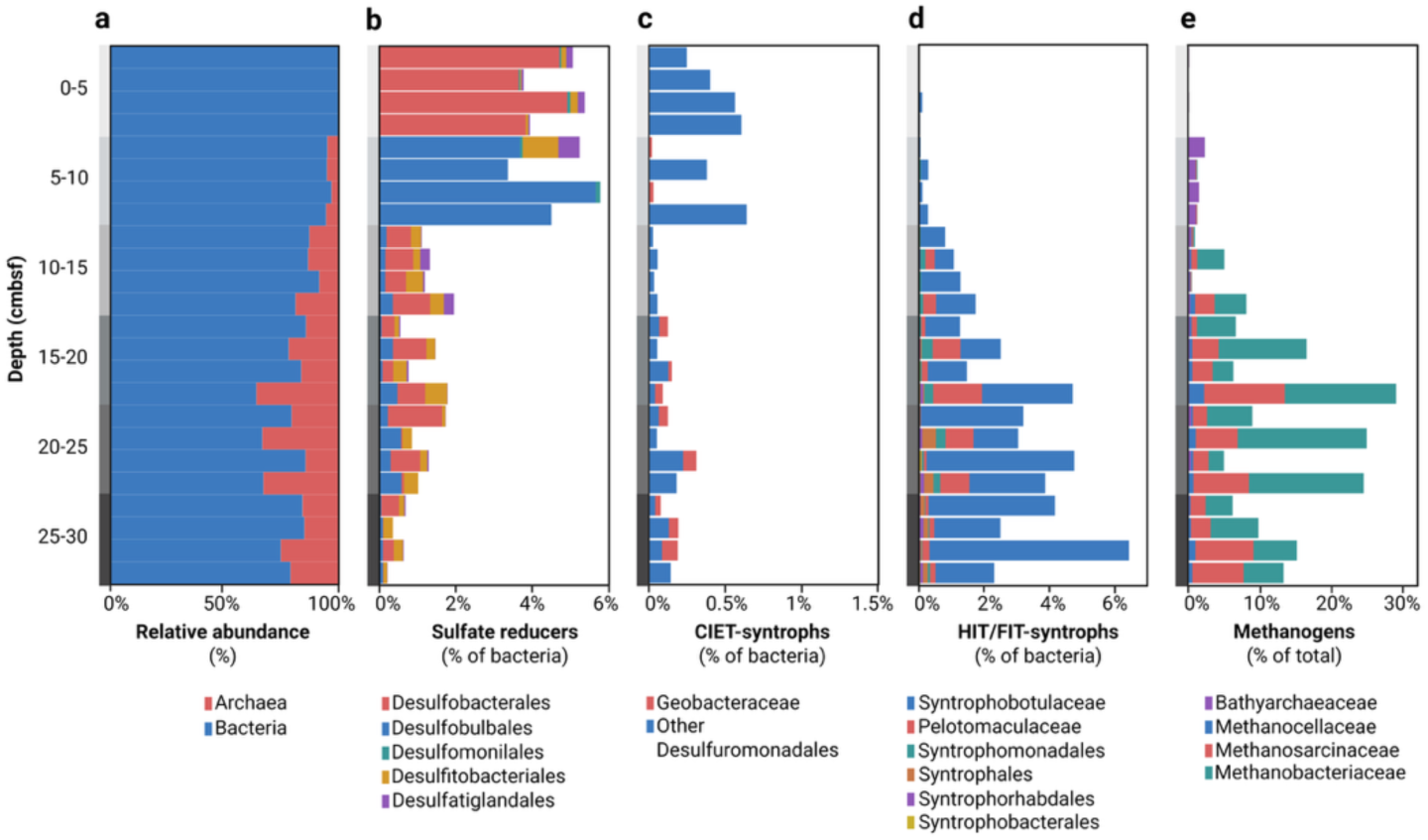
| **Sedimentary microbial community profiles from cores collected from Gyldensteen coastal lagoon.** Relative abundance through sediment depth of: **a,** bacteria and archaea; **b,** sulfate reducing bacteria (SRBs) as fraction of total bacterial reads; **c,** putative CIET-syntrophs as fraction of total bacterial reads; **d,** putative HIT/FIT- syntrophs as fraction of total bacterial reads; **e,** methanogenic archaea as fraction of total community reads. Data are shown for four replicate sediment cores per depth (n=4). The depth is shown as a gray-gradient on the y-axis.

The most striking microbial transition was the opposing depth distribution of sulfate-reducing bacteria (SRB) and canonical H_2_/formate-producing syntrophic lineages. SRBs concentrated in the upper 10 cm and declined sharply below (Fig. 2b). They also showed clear depth partitioning, Desulfobacterales dominated at 0-5 cm and Desulfobulbales dominated at 5-10 cm. In contrast, H_2_/formate-dependent syntrophs increased below 10 cm, matching the interval where sulfate declined and methane accumulated. This pattern indicates a transition from sulfate-reduction-dominated carbon mineralization in upper sediments to syntrophy-driven organic matter degradation in deeper, methane-rich layers.

We screened for potential CIET partners. Geobacteraceae a family containing established electroactive bacteria capable of CIET/DIET interactions (Kato et al., 2012; Lovley, 2017; Rotaru et al., 2014a; Rotaru, et al., 2014b) remained at very low abundance near and below the SMTZ (∼0.1% of bacterial reads), with only slight increases in deeper horizons (Fig. 2c). This low representation matches reports from Bothnian Bay and Skagerrak/North Sea (Reyes et al., 2016). We also screened for other Desulfuromonadia, a class including several EET-capable and CIET-associated lineages (Jovicic et al., 2026), well represented in Bothnian Bay methanic sediments (Rotaru et al., 2018). However, Desulfuromonadia is functionally heterogeneous and cannot be interpreted as direct CIET evidence without physiological or genomic support. In Gyldensteen sediments, Desulfuromonadia were more abundant than Geobacteraceae, but still reached ≤0.25% of bacterial reads below the SMTZ. Both Geobacterales and other Desulfuromonadia were poorly represented in the methanic zone, indicating that putative CIET partners were unlikely primary drivers of organic carbon turnover at this site.

By contrast, H_2_/formate-transferring syntrophs (HIT/FIT) far exceeded CIET candidates in abundance. HIT/FIT syntrophs increased below 10 cm, coinciding with SRB decline and methane accumulation onset (Fig. 2d), and included lineages that oxidize organic compounds in association with H_2_/formate-consuming methanogens, such as Syntrophobotulaceae (Han et al., 2011), Pelotomaculaceae (De Bok et al., 2005; Qiu et al., 2006; Imachi et al., 2007), Syntrophomonadales (Kaspar et al., 1987; Sekiguchi et al., 2000; Zhang et al., 2005)*, Syntrophales* (Jackson et al., 1999; Schöcke & Schink, 1997; De Bok et al., 2001), Syntrophorhabdales (Qiu et al., 2008), and Syntrophobacterales (Boone & Bryant, 1980; Wallrabenstein & Hauschild, 1995; Harmsen et al., 1998). Notably, a single Syntrophobotulaceae taxon, *Gracilibacter* sp001516055 accounted for nearly all of this increase. It was undetectable in the upper 10 cm, increased below this depth and reached maximum relative abundance below 25 cm. In GTDB, *Gracilibacter* sp001516055 is placed within Syntrophobotulaceae (Desulfitobacteriales; (Parks et al., 2018)), whereas the type species of the genus *G. thermotolerans*, is a glucose-fermenting bacterium classified in Gracilibacteraceae (Lee et al., 2006). Its putative syntrophic role is therefore inferred from its family affiliation, which includes the syntrophic glycolate oxidizer *Syntrophobotulus glycolicus* (Friedrich et al., 1996; Han et al., 2011). The concentration of a single putative syntroph, rather than a taxonomically diverse guild, suggests that HIT/FIT-syntrophy in these sediments, may rely on a highly specialised partnership.

The archaeal community supported this interpretation. H_2_/formate-utilizing methanogens showed depth distributions similar to those of HIT/FIT-syntrophs (Fig. 2e). *Methanobacterium,* a genus of known H_2_-utilizers (Liu & Whitman, 2008), dominated at ∼30- 38% of the archaeal reads (Fig. S1). Methanocellaceae, Methanospirillaceae and Methanomassilicoccaceae remained at trace levels throughout. Below 15 cm depth, a single Type II *Methanosarcina*, sp020804225, increased to ∼9-16% of archaeal reads (Fig. S1). Type II *Methanosarcina* are acetoclastic methanogens; their deeper maximum likely reflects reduced competition for acetate with sulfate reducers in the methanic zone where sulfate was low. Although *Methanosarcina* sp020804225 (aka *M. lacustris* strain DH-2), has demonstrated DIET capability with *Geobacter metallireducens* (Zhou et al., 2021), putative electrogenic partners were minimally represented in Gyldensteen sediments. Instead, the coincident depth distributions of *Gracilibacter* sp001516055 and *Methanobacterium* suggest that organic carbon turnover in the methanogenic zone proceeds mainly via HIT/FIT-dependent syntrophy.

### Conductive particles do not promote CIET in Gyldensteen slurry microcosms

To test whether conductive particles could redirect Gyldensteen syntrophic communities towards CIET-type interactions, we established slurry microcosms from sediments collected below 20 cm depth, spanning the SMTZ and deeper methane-rich interval. Slurries were incubated on native sedimentary substrates alone or with acetate amendment; each supplied with magnetite, granular activated carbon (GAC), ceramic beads (non-conductive particle control), or no particles.

Methane production increased after ∼28 days in all treatments, but conductive particles (magnetite, GAC) did not stimulate methane formation (Fig. 3a, 3b). In incubations relying on native sedimentary substrates, particle additions reduced final methane accumulation relative to no-particle controls, regardless of conductivity (Fig. S2a), indicating a non-specific negative effect. This inhibition was absent in acetate-amended incubations, where acetoclastic methanogens could bypass syntrophic organic-matter turnover. Conductive particles thus failed to enhance methane production from either native substrates or acetate.

**Fig. 3.**
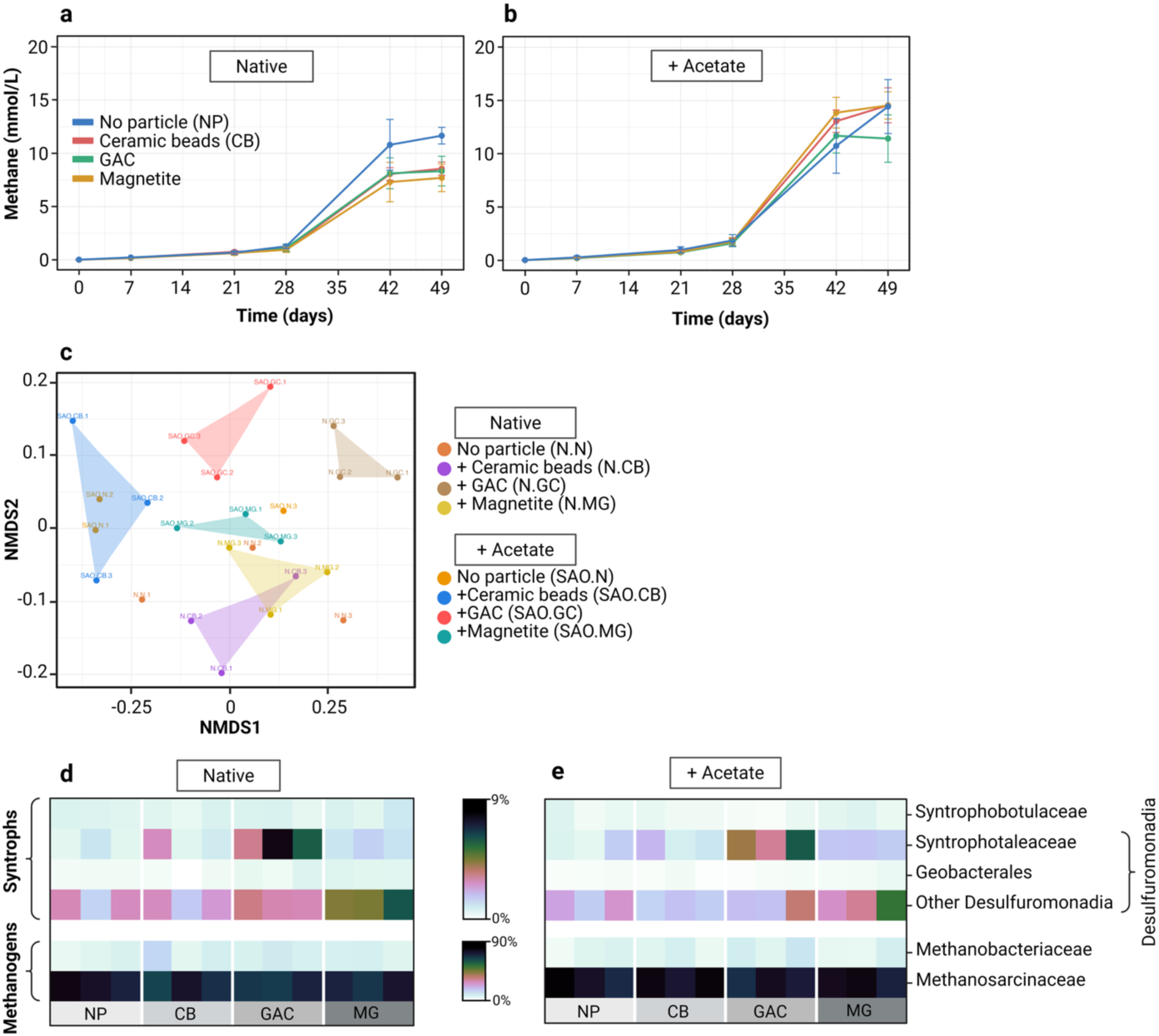
**| Absence of a significant conductive-particle effect on methanogenesis and the methanogenic microbiome.** Methane production in incubations **a,** without added substrate and relying on native sedimentary substrates, and **b,** with 10 mM acetate amendment. **c,** Non-metric multidimensional scaling (NMDS) ordination based on Bray–Curtis dissimilarities. **d,** Heatmaps showing the relative abundance of methanogens and putative syntrophic partners in microcosms with native sedimentary substrates. **e,** Heatmaps showing the relative abundance of methanogens and putative syntrophic partners in acetate-amended microcosms.

Despite absent methane stimulation, endpoint communities differed among treatments, without clear particle conductivity-based patterns (Fig. 3c). Non-metric multidimensional scaling (NMDS) ordination based on Bray-Curtis dissimilarities showed treatment-associated clustering (stress = 0.109; Fig. 3c). PERMANOVA confirmed significant effects of substrate amendment (R² = 0.136, F = 3.90, p = 0.001) and particle type (R² = 0.202, F = 1.93, p = 0.008), without significant interaction between the two factors (R² = 0.103, p = 0.445). Pairwise comparisons identified GAC as the main driver of community compositional shift, which diverged significantly from communities exposed to ceramic beads (R² = 0.196, p = 0.032), magnetite (R² = 0.149, p = 0.044), and no-particle controls (R² = 0.173, p = 0.049). Communities exposed to magnetite and ceramic beads did not differ significantly from no-particle controls (p > 0.05) indicating that conductivity did not drive the community shifts.

The bacterial response did not indicate enrichment of a canonical CIET-type community. *Gracilibacter* sp001516055, the predominant syntrophic ASV in deeper methanic layers was retained reaching ∼0.5-1% of all bacteria in all slurry microcosms independent of conductive material additions (Fig. 3d-e), as expected of a regular HIT/FIT syntroph (Chen et al., 2014) Instead, *Syntrophotalea* a member of Desulfuromonadia, showed the strongest response. Poorly represented in the original sediments (<0.1%), it became abundant in all slurry incubations, reaching the highest relative abundance in the presence of GAC (∼3–9% of the bacterial community). A single species, *Syntrophotalea_A* sp013619105, was significantly promoted by GAC (Kruskal–Wallis test, adjusted p = 0.027, n = 3; Fig. S3).

Other uncharacterized Desulfuromonadia families also increased, reaching ∼1.8–3.6% of the bacterial community across treatments and ∼5–7% with magnetite. However, Geobacteraceae, the lineage most directly associated with CIET-syntrophy remained low in all treatments (≤0.5% of all bacteria). Most other HIT/FIT-syntrophs also remained poorly represented (≤0.1%). GAC and magnetite thus selected for specific Desulfuromonadia lineages, but not for a Geobacteraceae-dominated CIET consortium.

The archaeal community showed little responsiveness to conductive particles compared to the bacterial community. In original sediments, Methanobacteriaceae (∼30-38% of archaea) and Methanosarcinaceae (∼9-16% of archaea) were the best represented methanogenic families. In slurries, this pattern reversed: Methanosarcinaceae increased to ∼74–85% of archaea, while Methanobacteriaceae declined to ∼5–10% of archaea, regardless of particle treatment (Fig. 3d, 3e, Fig. S3). This *Methanosarcina* enrichment reflects incubation conditions favoring this lineage independent of conductive particles.

Conductive-particle amendments caused taxon-specific community shifts (Fig. S3) without stimulating methane production or enriching a CIET-type consortium. GAC produced the strongest community shift, mainly reflecting enrichment of *Syntrophotalea* and other Desulfuromonadia. GAC did not impact Geobacteraceae, whereas magnetite caused a weak increase in Geobacteraceae, which remained at low relative abundance (≤0.5% of bacteria). Gyldensteen slurry microcosms therefore showed no effective rewiring toward CIET-syntrophy. Instead, the data indicate an increased *Methanosarcina: Methanobacterium* ratio co-occurring with selective enrichment of *Syntrophotalea* and other Desulfuromonadia.

This pattern reinforces a broader interpretation: although Gyldensteen sediments contain iron minerals and low-abundance potential CIET-partners, conductive particles could not redirect syntrophy from HIT/FIT to CIET. Instead, slurry incubations retained HIT/FIT-syntrophic metabolism but selected for different taxa. *Gracilibacter* sp001516055 was retained but no longer dominated, while *Syntrophotalea* (rare in the original sediments) became a prominent syntrophic fermenter. *Methanobacterium* persisted as the H₂/formate-consuming methanogen, although at lower relative abundance, and acetoclastic Type II *Methanosarcina* sp020804225 became the most abundant archaeon, likely supported by fermentation-derived acetate rather than by direct participation in HIT/FIT electron transfer.

The co-enrichment of *Syntrophotalea* and *Methanosarcina* in our slurries mirrors results from ethanol-amended marsh incubations with and without magnetite (Block et al., 2025). This suggests the *Syntrophotalea-Methanosarcina* association reflects a common syntrophic response to the slurry incubation conditions, independent of organic substrate or conductive particle presence. Although *Syntrophotalea carbinolica* and Type I *Methanosarcina barkeri* are known to grow syntrophically on ethanol via H₂-transfer (Rotaru et al., 2014a), this specific partnership is unlikely to operate in our slurries: the *Methanosarcina* present is a Type II (strictly acetoclastic) lineage that cannot use H₂. Instead, *Syntrophotalea* in our incubations probably ferments organic substrates released during slurry preparation, transferring H₂/formate to *Methanobacterium* and acetate to *Methanosarcina*.

### Methanogenic versatility: hydrogenotrophy, acetoclasty, and methylotrophy

Since conductive particles did not shift this community toward CIET syntrophy, we next examined the methanogenic community itself to determine which methanogens are first responders and which methanogenic pathways they drive. We incubated sediment slurries on distinct methanogenic substrates: H_2_:CO_2_ (hydrogenotrophic); acetate with antibiotics (acetoclastic, kanamycin and ampicillin were added to inhibit bacterial competition) and monomethylamine (methylotrophic).

Methane production occurred on all substrates, increasing after ∼14 days, with maximum rates occurring during the final seven days. This demonstrates metabolic flexibility across the methanogenic community. Endpoint communities diverged significantly by substrate addition (NMDS analysis stress = 0.035, Fig. 4b) indicating substrate-specific selection. PERMANOVA confirmed a significant effect of substrate amendment on community composition (R² = 0.546, F = 3.60, p = 0.001). Betadisper analysis showed no significant difference in within-group dispersion among treatments (F = 1.00, p = 0.422), indicating that the PERMANOVA result reflects true compositional divergence between substrate-driven communities rather than differences in group variance.

**Fig. 4.**
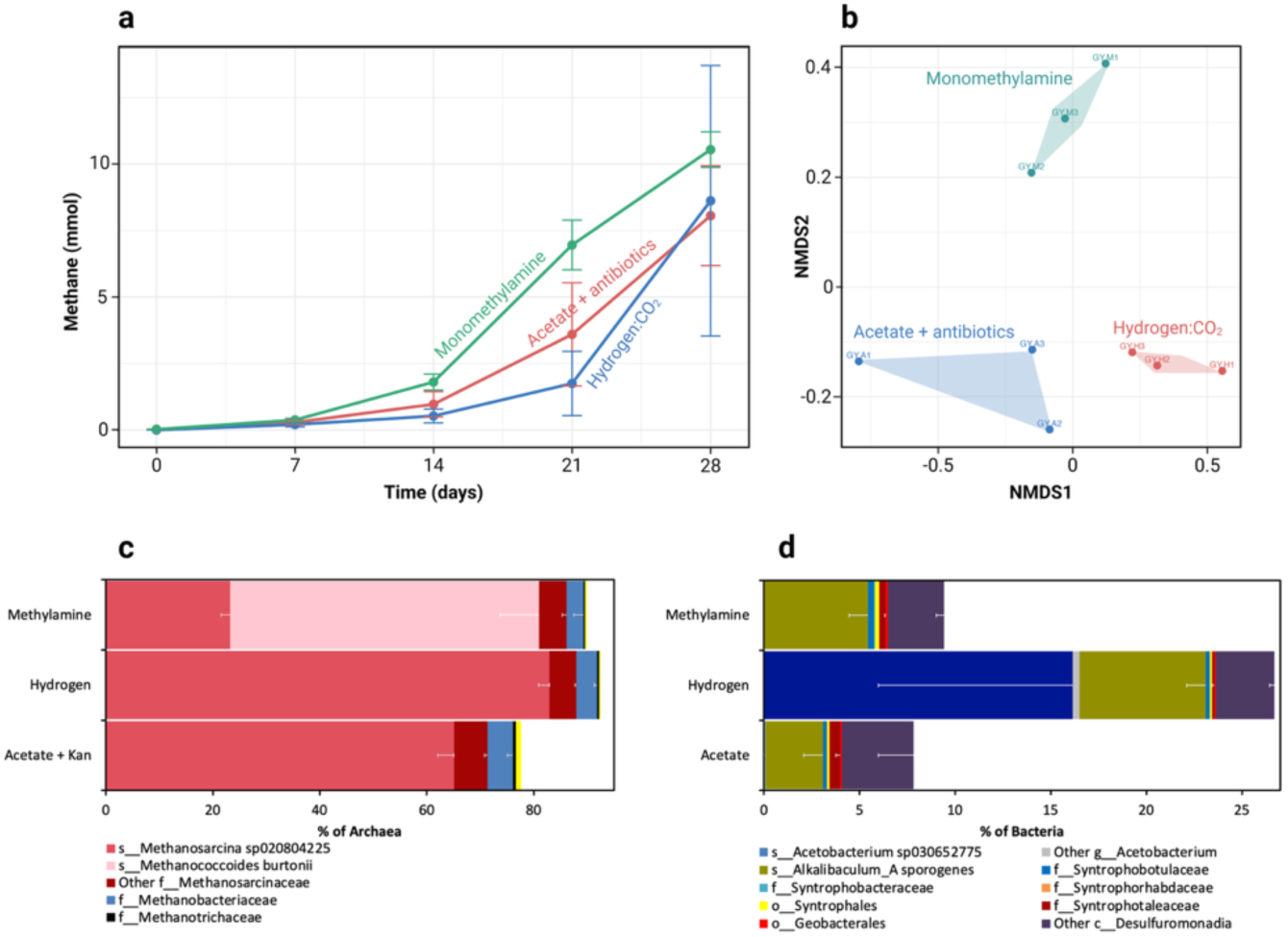
**| Community responses to incubations with various methanogenic substrates. a,** Methane production from acetate, H_2_:CO_2_, and monomethylamine **b,** Non-metric multidimensional scaling (NMDS) ordination based on Bray–Curtis dissimilarities **c,** Relative abundance of methanogens, **d,** Relative abundance of CIET, HIT/FIT syntrophic bacteria and acetogenic bacteria.

Effective acetoclastic methanogenesis was revealed by the antibiotic treatment. Acetate drove methane production as effectively as H_2_:CO_2_, despite acetoclastic methanogenesis being thermodynamically less favorable than hydrogenotrophic methanogenesis under standard conditions. Previous work in Skagerrak sediments, Denmark, reported *in situ* rates of hydrogenotrophic methanogenesis ∼10-times higher than acetoclastic rates (Parkes et al., 2007). The high acetoclastic methanogenesis observed here likely reflects antibiotic removal of bacterial competitors. This is consistent with a comparison of acetate incubations with and without antibiotics: antibiotic incubations yielded ∼8 mmol/L methane by day 28 (Fig. 4a) versus only ∼2-3 mmol/L methane without antibiotics (Fig. 3b). Antibiotic inhibition of competing bacteria thus revealed the maximum acetoclastic capacity of the methanogenic community.

Acetogens likely supplied the acetate for effective acetoclastic methanogens in incubations provided with H_2_:CO_2_ as the sole added substrate. *Methanosarcina* sp020804225 (strain DH-2) was the best represented methanogen in both acetate (∼65 % of archaea) and H_2_:CO_2_ incubations (∼83% of archaea) (Fig. 4c). However, sp020804225 is a type II *Methanosarcina,* which are strictly acetoclastic and cannot directly use H₂:CO₂ (Rotaru et al., 2025). In H_2_:CO_2_ incubations, acetogens (e.g., *Acetobacterium*, *Alkalibaculum*), were the best represented bacteria (∼23% of the bacterial reads, Fig. 4d) converting H₂:CO₂ to acetate via the Wood-Ljungdahl pathway (Ragsdale & Pierce, 2008). This acetogen:methanogen partnership likely explains the slower methane onset on H₂:CO₂, *Methanosarcina* likely requiring bacterial-generated-acetate to accumulate before initiating methanogenesis.

Furthermore, we observed methylotrophic specialization. In monomethylamine incubations, *Methanococcoides*, a methylated compound specialist, was the best represented methanogen (∼50% of archaeal reads) outcompeting *Methanosarcina* (∼25% of archaeal reads) (Fig. 4c). This reflects immediate adaptation to substrate availability.

HIT/FIT syntrophs respond to thermodynamic constraints while canonical CIET syntrophs (Geobacteraceae) remained ≤0.1% of bacterial reads across substrate treatments. HIT/FIT syntrophs showed lower overall relative abundance in methanogenic substrate incubations (lowest ∼0.4% on H_2_:CO_2_, highest ∼0.9% on methylamine and acetate with antibiotics) compared to native and acetate without antibiotic (lowest ∼1.6% on acetate without antibiotics and highest ∼7.2% on native substrates with GAC). The sharp decline to ∼0.4% in H_2_:CO_2_ incubations is consistent with thermodynamic inhibition (Fig. 4d), added H_2_ renders syntrophic degradation of native substrates unfavorable, as expected for obligate H_2_-producing syntrophs. In contrast, acetogens increased dramatically from ∼0.4-2.4% on native substrates to ∼23% in H_2_:CO_2_ incubations, suggesting they are primary H_2_ consumers producing acetate for the strictly acetoclastic Type II *Methanosarcina* best represented in these slurries.

### Implications

Conductive particles have been hypothesized to shape methane formation and methanogenic guilds in coastal and freshwater environments, and previous studies showed that this is indeed the case for coastal Bothnian Bay sediments (Rotaru et al., 2018) and lake sediments (Rotaru et al., 2019). Both systems were iron-rich in both soluble Fe^2+^ in porewaters and solid-phase iron in sediments, their communities responded rapidly to conductive particle additions, and removal of the conductive matrix collapsed the key syntroph-methanogen partnership, leading to the conclusion that conductive matrices were necessary to sustain these interactions. Gyldensteen Lagoon presented an apparently similar setting (coastal, iron-mineral rich, methanic) yet behaved differently. Porewater Fe^2+^ was low, solid-phase iron was high but dominated by poorly reactive fractions with no detectable magnetite, and the resident community was built around HIT/FIT partnerships, with CIET-associated taxa at low to undetectable abundance. Under these conditions, magnetite amendments failed to rewire the community toward a CIET-syntrophic type of partnership, and although GAC selectively enriched specific HIT/FIT-syntrophic bacteria (notably *Syntrophotalea*), it did not increase methanogenesis rates. The immediate impact of conductive particles on methane formation and community restructuring is therefore not a general property of iron-rich coastal sediments but is contingent on the mineralogical and microbial starting state. This suggests that the form of iron matters more than its bulk concentration. The presence of magnetite may be a more reliable predictor of CIET potential in sediments than the size of the bulk solid-phase iron pool. Furthermore, these results suggest that, in microbiomes already organised around H₂/formate transfer, conductive particles cannot toggle the electron-transfer mode from HIT/FIT to CIET.

These findings carry implications beyond natural systems. Conductive particle amendments are widely promoted to enhance methane yields in anaerobic digesters (Kato et al., 2012a, 2012b; Zhao et al., 2020) and bioelectrochemical systems (Park et al., 2018; Wu et al., 2020). Our results indicate that the benefits of such amendments are contingent on the pre-existing syntrophic guild. Where HIT/FIT-syntrophy is already entrenched, and CIET-capable taxa are scarce, certain particle additions could produce taxon-specific shifts without yield gains. For engineering applications, prescreening inocula for electroactive lineages may therefore be more decisive than the choice of the conductive particle itself. Because the catalogue of CIET-capable taxa is likely incomplete, 16S-based screening alone is insufficient; functional approaches such as electrode-based enrichments or activity assays may be needed to detect novel CIET-capable organisms.

Restoration of coastal wetlands is accelerating under the UN Decade on Ecosystem Restoration (Cadier et al., 2020). In Gyldensteen, methanogenesis is sustained by H₂/formate-based syntrophy coupled to a flexible methanogen community spanning hydrogenotrophic, acetoclastic, and methylotrophic guilds. Establishing how widespread this architecture is across restored coastal systems is a prerequisite for any pathway-resolved prediction of methane fluxes from human-impacted environments.

## Conclusion

Gyldensteen Lagoon methanic sediments combine features invoked as CIET-favorable, coastal setting, shallow SMTZ, substantial solid-phase iron, yet host a syntrophic community organized around H_2_/formate-transfer rather than electron exchange via conductive particles. *Geobacterales*, which includes CIET-associated lineages, were at trace abundance in the methanic zone, while a *Syntrophobotulaceae Gracilibacter*-population and *Methanobacterium* represented the *in situ* syntrophic community. The methanogens in these sediments were functionally flexible, supporting hydrogenotrophic, acetoclastic and methylotrophic methanogenesis with *Methanosarcina* and *Methanococcoides* as primary responders.

Conductive particle amendments did not rewire the community. Neither magnetite nor GAC stimulated methane production, nor enriched a CIET consortium. GAC selectively enriched *Syntrophotalea*, but this effect was not shared by magnetite so it cannot be attributed to particle conductivity. In sediments lacking detectable magnetite, this persistence of HIT/FIT syntrophy indicates persistence of HIT/FIT syntrophy indicates that pre-established HIT/FIT networks resist redirection toward CIET. Iron-rich coastal sediments are therefore not inherently CIET-prone, and conductive particles cannot be assumed to toggle methanogenic syntrophy from HIT/FIT to CIET in systems where the appropriate microbial partners for CIET are absent.

### Materials and Methods Sampling

In April 2024 we sampled sediment from Gyldensteen Coastal Lagoon, located at the northern of Fyn Island in Denmark (55.5781° N, 10.1587° E). Six sediment cores were collected manually using PVC coreliner. The cores (50 cm length x 7 cm diameter) were sealed with rubber stoppers to avoid exposure to the atmosphere. Twenty-four hours after sampling, the cores were processed inside a glove bag (AtmosBag, Aldrich) under an anoxic N_2_ atmosphere to prevent oxygen exposure.

Sediment was sectioned into 5 cm intervals. Three cores were sampled for geochemical characterization (CH_4_, SO_4_, Fe^+2^, Fe in sediment and porosity) and microbial compositions (DNA). For downstream incubations, three cores were sampled only from 20-40 cm depth; sediment was place in Duran bottles secured with rubber stoppers, with a headspace of N_2_:CO_2_ 80:20 mix. Samples were stored at 4 °C until used for incubations.

### CH_4_ - in situ

For dissolved methane measurements, 3 mL of sediment was transferred into a 20 mL serum vial containing 4 mL of supersaturated NaCl solution to stop any microbial activity. Vials were sealed with butyl rubber stoppers and crimp caps, shaken vigorously and stored inverted at 4 °C until gas phase analysis. Methane concentration in the headspace was determined by injecting 200μl in a Trace 1300 gas chromatograph (Thermo-Scientific) equipped with a TG-Bond Msieve 5A column (30 m × 0.53 mm × 50 μm) and a flame ionization detector (FID). Nitrogen was used as the carrier gas at a 5 mL/min flow rate. The oven was maintained at an isothermal temperature of 150 °C, while the injector and detector temperatures were set at 200 °C. Methane quantification was based on external calibration using in-house prepared gas standards, ranging from 0.01% to 20% CH_4_ in N_2_.

### SO_4_ in porewater

For sulfate concentration, inside a glove bag (AtmosBag, Aldrich) under an anoxic N_2_ atmosphere; 45 ml sediment for section was sampled by scooping sediment into 50 mL Falcon tubes and centrifuged them, 2ml of porewater was filter sequentially via 0.45 µm and 0.22 µm and storage at 4 °C until analysis. ICS-1500 Ion Chromatography System (Thermo Fisher Scientific), equipped with an AS50 autosampler and an IonPac AS22 column coupled to a conductivity detector (31 mA). The eluent used was 4.5 mM Na₂CO₃ with 1.4 mM NaHCO₃, and the analysis was performed isothermally at 30 °C with a flow rate of 1.2 mL/min. Calibration curves were generated using in-house standards ranging from 10 μM to 1000 μM sulfate and nitrate, which were run alongside the diluted samples to ensure accurate quantification.

### Porewater and solid Fe phases in sediment

For Fe^2+^ measurements, 100 µL of porewater was sampled and added to an eppi tubes contained 900 µL of 0.5 M HCl to fixed samples and storage at 4 °C until further analysis. Fe^2+^ was determined using the ferrozine assay (Lovley & Phillips, 1987). To determinate iron 5 ml of sediment was subsampled from each section (5 cm depth intervals) and stored at -20 °C until extraction of the different iron fractions. Four different extraction methods were applied: sodium acetate extraction to dissolve Fe-carbonates; sodium dithionite extraction to dissolve Fe-oxides; oxalate extraction to dissolve Fe-magnetite; and extraction with HCl (12 M) to dissolve poorly reactive Fe (Kostka & Luther, 1994; Thamdrup et al., 1994). Concentrations in the supernatant were analyzed undiluted by flame atomic absorption spectroscopy (AAS).

### DNA extraction

For molecular analyses, 5 mL of sediment were collected and injected into sterile 15 mL Falcon tubes containing a 1:1 v/v 5 mL RNA-later solution (Invitrogen RNAlater Solution. Thermo Fisher Scientific) (Rotaru et al., 2018). Samples were then immediately frozen at -20 °C until further processing. Prior to DNA extractions, RNAlater was removed by centrifugation (10,000 x g) and washing out the sample with PBS 1x (1ml per 0.5 g of sendiment). DNA extractions of all core sections (from 0 to 40 cm), sediment (from 20-40 cm) prior incubations, slurries (sediment and media), and all the incubations from particle experiment were carried with the Qiagen DNeasy PowerSol Pro kit, following the manufacturer’s protocol. For substrate incubations, DNA extractions were carried using a phenol-chloroform extraction method (Angel et. al., 2021). DNA was quantified using the Qubit dsDNA HS Assay Kit (Thermo Fisher Scientific, USA).

### Sequencing

The DNA extracted from this samples were amplified with the primers: 515F-modified: 5′- GTGYCAGCMGCCGCGGTAA-3′ (Parada et al., 2016) and 806R-modified: 5′- GGACTACNVGGGTWTCTAAT-3′ (Apprill et al., 2015) targeting both bacteria (83.6% coverage) and archaea (83.5% coverage).

### Bioinformatic analysis

Raw reads were processed using the QIIME2 pipeline followed by quality filtering, denoising, and chimera removal using DADA2 (Callahan et al., 2016) to generate Amplicon Sequence Variants (ASVs). Taxonomy was assigned with the q2-feature-classifier classify-sklearn merhod (Bokulich et al., 2018) using the naïve Bayes classifier trained on the Genome Taxonomy Database (GTDB, release 220; Parks et al., 2018) with diverse-habitat taxonomic weights (Kaehler et al., 2019). Statistical analysis and data visualization were performed using R v.4.5.2 (R Core Team, 2021) using functions from the phyloseq v.1.50.0 (McMurdie & Holmes, 2013), microbiome v.1.23.1 (Lahti et al., 2017), vegan v.2.6-8 (Oksanen et al., 2019), and ggplot2 v.3.5.1 (Wickham, 2016).

### NMDS analysis

Differences in microbial community composition were visualized separately for each experiment using Non-metric Multidimensional Scaling (NMDS) based on Bray–Curtis dissimilarities. Statistical differences between groups were assessed using permutational multivariate analysis of variance (PERMANOVA; adonis2, vegan v2.6) with 999 permutations. Pairwise comparisons between treatments were performed using pairwise.adonis2 with Benjamini-Hochberg p-value correction. Homogeneity of multivariate dispersions was verified using betadisper followed by a permutation test (999 permutations).

### Substrate incubations

To identify the community involved in methanogenesis, sediment from 20-40 cm depth was used for incubations. Three different substrates were used: H_2_:CO_2_, monomethylamine and acetate. Slurries were prepared in an N_2_ filled anaerobic chamber in the laboratory, 4 g of sediment were weighted and added into a 20 mL vials with 9 mL of medium DSMZ 141c.

### Particles incubations

To understand Syntrophic Acetate Oxidation under the presence of conductive particles, incubations with 4 g of sediment and 9 mL of medium DSMZ 141c were amended with 5 mM acetate. Two electrically conductive particle types; granular activated carbon (GAC; 0.1 g/10 mL, Merck) and magnetite (MG, 0.1 g/10 mL, Sigma-Aldrich) were selected. To observe the effect of the addition of particles in the community, ceramic beads baked for 6 hours at 450 °C, were used as a no conductive particle control. 0.1 g/L of each material was weighed, added to vials, overlaid with 200 µl ultrapure water for wet sterilization, degassed for 3 minutes with N_2_:CO_2_ 80:20 mix, and autoclaved at 121 °C for 25 minutes. Control incubation without conductive particles were carried out to identify weather the organics in sediment served as substrate for methanogenesis. All incubations were carried out at room temperature (20 °C) in five replicates. Methane was measured every week.

## Acknowledgements

We acknowledge funding from the European Research Council (ERC Consolidator Grant to AER, grant no. 101045149). We thank Lasse Ørum Smidt for help with both rounds of sediment sampling, Konstantinos Anestis and Ghazaleh Gharib for their assistance during the first round in Gyldensteen lagoon, and Erik Laursen for his help with DNA extractions.

## Notes

### Competing Interest Statement

The authors have declared no competing interest.

