## Supplementary File for "Conductive particles do not favour electric syntrophy in sediment slurries from a restored coastal lagoon"

for

*Correspondence: arotaru@biology.sdu.dk


*Content*

Supplementary figures:


Fig. S1. Depth profiles of the dominant putative syntrophic bacterial and methanogenic taxa in Gyldensteen lagoon sediments.

Fig. S2. Total accumulated methane after 49 days of incubation of Gyldensteen sediment in slurry microcosms with and without particles.

Fig. S3. Bacterial and archaeal community composition in Gyldesten sediment slurries with and without particles.

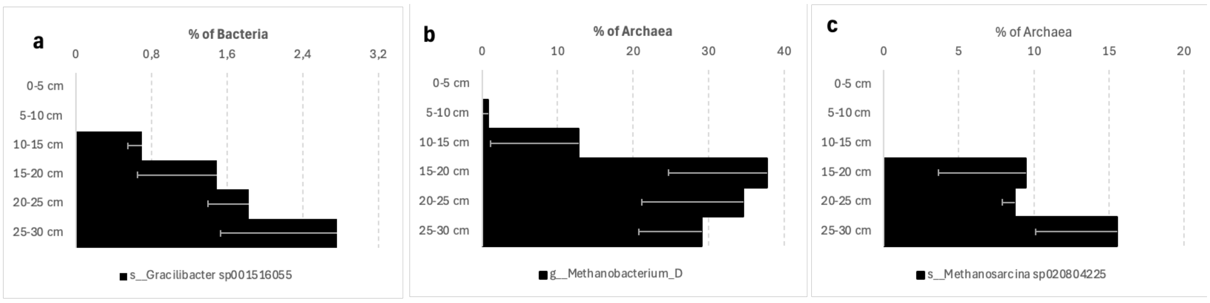


**Fig. S1** | Depth profiles of the dominant putative syntrophic bacterial and methanogenic taxa in Gyldensteen lagoon sediments. Relative abundance through sediment depth of: a, s__Gracilibacter sp001516055, shown as a fraction of total bacterial reads; b, g__Methanobacterium_D, shown as a fraction of total archaeal reads; and c, s__Methanosarcina sp020804225, shown as a fraction of total archaeal reads. Bars show mean relative abundance across four replicate sediment cores per depth (n = 4), with error bars indicating standard deviation.

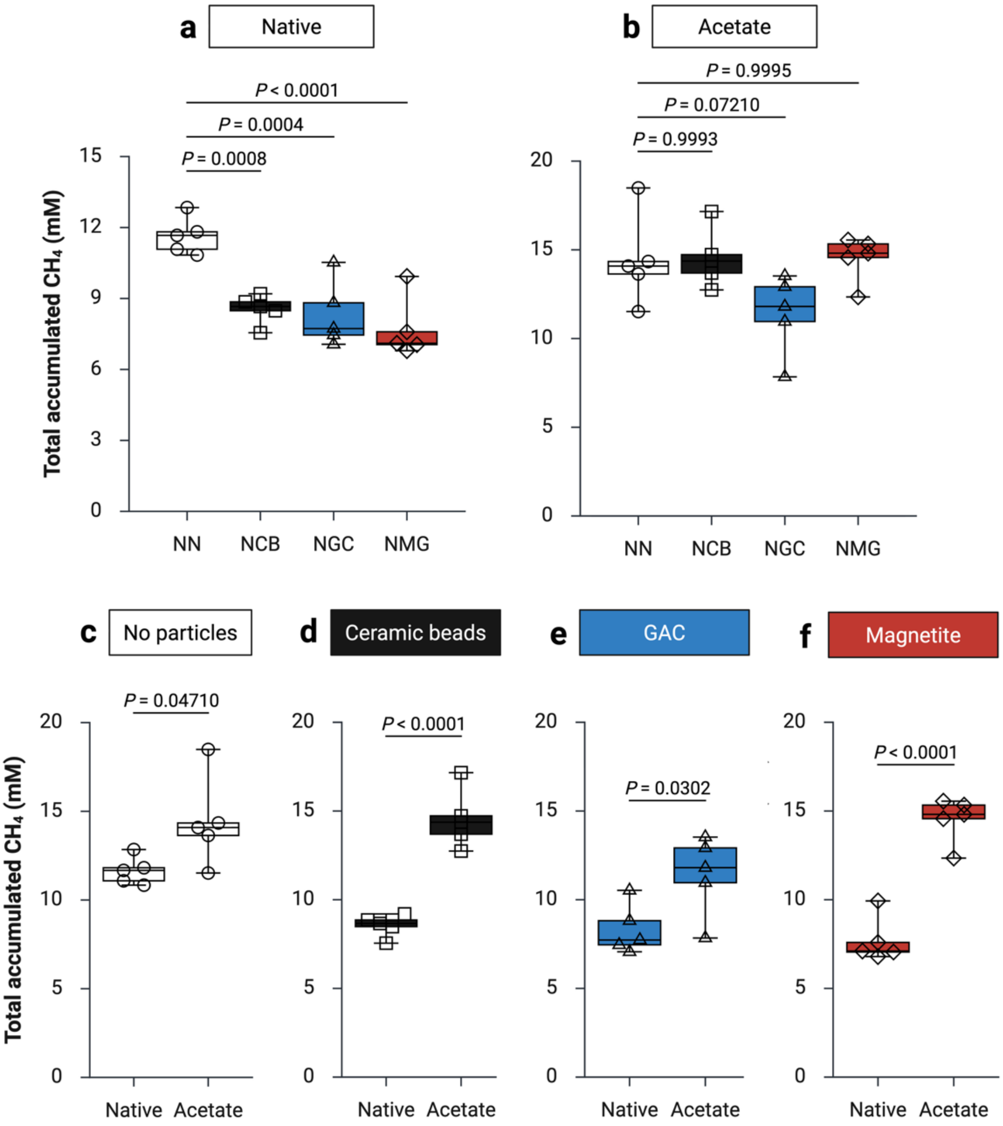


**Fig. S2** | Total accumulated methane after 49 days of incubation of Gyldensteen sediment in slurry microcosms with and without particles. **a,** Slurry microcosms incubated without added substrates, relying only on native substrates present in the sediment, with or without particle ammendments. **b,** Slurry microcosms incubated with acetate addition, with or without particle ammendments. **c-f,** Comparisson of methane accumulation between native-substrate and acetate-amended incubations within each particle condition: no particle (**c**), ceramic beads (**d**), granular activated carbon (**e**) and magnetite (**f**). Boxes show the interquartile range with the median; whiskers indicate the data range; symbols represent individual biological replicates (n = 5). P-values are shown above the plots only if significant. NN, no particles; NCB, ceramic beads; NGC, granular activated carbon; NMG, magnetite.

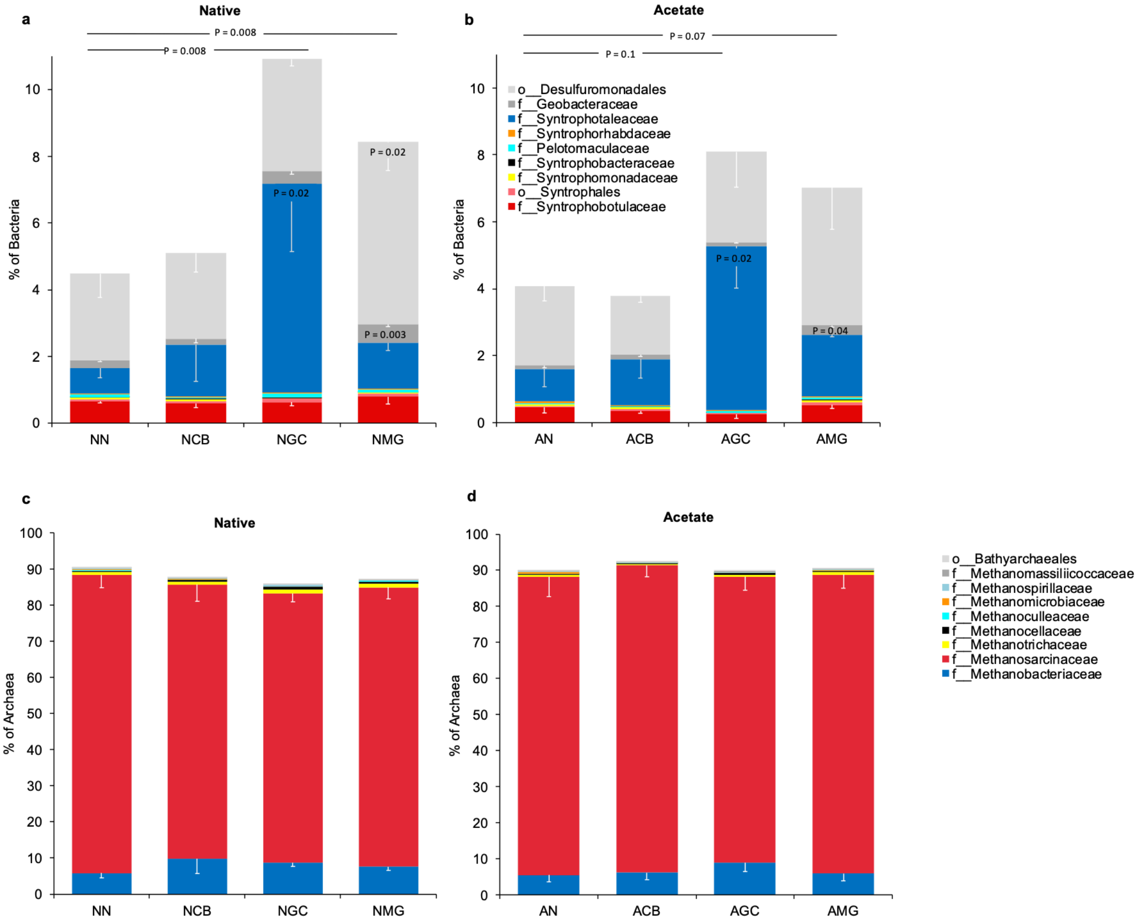


**Fig. S3** | Bacterial and archaeal community composition in Gyldesten sediment slurries with and without particles. **a,** Bacteria lineages in incubations with native substrates and **b,** in acetate incubations, c, Archaeal families in incubations with native substrates and **d,** in acetate incubations. N: native substrates A: acetate amendment. Treatments: NN/AN: no particle controls; NCB/ACB: ceramic beads control; NGC/AGC: granular activated carbon; NMG/AMG: magenetite; P-values indicate significant differences from no-particle controls (unpaired t-test). Error bars represent standard deviation ($n = 3$ biological replicates).
